# Beyond final answer accuracy: how supervised fine-tuning and reinforcement learning shape biological reasoning in LLMs

**DOI:** 10.64898/2026.12.19.775421

**Authors:** Almudena Espin-Perez, Barbara Bodinier, Lucile Ter-Minassian, Nathan Bigaud, Xavier Fontaine, Gaëtan Dissez, Lucie Gillet, John Klein, Gilles Wainrib, Roberta Codato

**Affiliations:** Owkin

## Abstract

Large Language Models (LLMs) hold immense potential to accelerate scientific discovery, yet their application to complex biology is limited by shortcut learning and post-hoc rationalizations. Evaluating models solely on final answer accuracy masks latent hallucinations in safety-critical fields. In this study, we built a framework generating over 9.2 million verifiable question-answer pairs from diverse multi-omic, pharmacological, spatial, and longitudinal data. A text-only TF-IDF classifier showed that some tasks can be partly solved from question wording alone, so such baselines are needed when benchmarking LLMs. Using strict entity-based splits to test generalization to unseen drugs and targets, we post-trained the Qwen3-32B architecture via Reinforcement Learning from Verifiable Rewards (RLVR) and Supervised Fine-Tuning (SFT) on expert-scored reasoning traces, and benchmarked it against frontier models. Across benchmarks, post-training yielded selective 10–15% accuracy gains in transcriptomic perturbation tasks and outperformed Claude Sonnet 4.5 in histomics (56.67% vs. 49.33%). However, overall accuracy gains across the broader benchmark remained modest, and several tasks remained near chance level for all models. Crucially, hybrid LLM-judge and expert analysis of 1,600 reasoning traces suggested that post-training reshaped model reasoning rather than static knowledge. RLVR achieved a 7-fold reduction in “silent inferential leaps,” increased reasoning strategy consistency across independent rollouts from 29% to 72%, improved experimental context engagement (drug concentration usage rose from 59.1% to 73.8%), and shifted reasoning from simple textbook recall to systems-level compensatory mechanisms. Our results show that RLVR can shift models from textbook recall toward more stable, uncertainty-aware, systems-level reasoning, and point to claim-level verification and careful SFT as the key next steps for biomedical use.

## I. Introduction

The rapid evolution of Large Language Models (LLMs) in executing complex, multi-step reasoning is creating a transformative opportunity to accelerate scientific discovery. However, despite their impressive performance on some reasoning tasks, LLMs still struggle with expert-level scientific reasoning in complex, high-stakes fields such as medicine and biology [1], [2]. Unlike mathematical proofs or coding problems, biological reasoning often requires interpreting ambiguous multi-omic observations where signal is often obscured by intrinsic noise, accounting for example for inter- and intra-patient-specific heterogeneity, and synthesizing knowledge across different layers of complexity (from molecular pathways to clinical phenotypes). Current models such as Med-PaLM2 [3], PubMedBERT [4] and cell2sentence [5] rely on static literature or domain specific text and perform well on standardised medical and biological benchmarks but fail on real-world cases where data is sparse or contradictory [3].

Advancements in “reasoning” models have shifted the focus from purely unsupervised next token prediction to objective-driven training that incentivizes structured thinking by rewarding adherence to specific formats and final answer accuracy. Inspired by the success of models like DeepSeek-R1 [6], the field is moving toward post-training techniques using Continued Pre-Training (CPT), Supervised Fine-Tuning (SFT), and Reinforcement Learning from Verifiable Rewards (RLVR). In the context of biology, RLVR allows a model to explore various reasoning paths, referred to as “Chains-of-Thought” (CoTs), and receive feedback based on the accuracy of the final conclusion. Recent systematic studies, such as Fesser et al. [7], have provided valuable foundational insights into this paradigm. By training over 100 biological reasoning models, the study established rigorous empirical scaling laws, stage-wise ablation studies, and optimal training recipes, demonstrating how CPT, SFT, and RLVR interact across in-domain and out-of-domain performance benchmarks. However, while such examples offer vital guidance on post-training compute allocation, empirical dynamics, and task-level accuracy metrics, they leave a critical gap: in safety-critical fields like drug discovery, evaluating whether a model gets the right answer is insufficient; we must understand *how* the model arrives at its conclusion. A model can easily achieve high empirical accuracy through post-hoc rationalization, shortcut learning, or ungrounded heuristics, masking dangerous latent hallucinations [8].

In this study we aimed to investigate the potential of general purpose LLMs post-training for specialized biomedical intelligence by leveraging experimental data to incentivize genuine systems-level biological reasoning rather than memorized pattern retrieval. Building upon the previously introduced model OwkinZero [9], we present an end-to-end pipeline for training a reasoning model tailored for biology and personalized medicine. Our main contributions are: (i) the training of a simple language-based model that provides a baseline performance for post-training larger LLM models, (ii) expert-supervised transformation of data from biomedical databases into complex reasoning prompts with verifiable outcomes and expert-generated answers used for RLVR rewards setting, (iii) the study of how post-training general-purpose LLMs changes its answers and performances on a biology Q&A dataset benchmark, and (iv) how the same post-training shapes the quality of traces, exhibiting new and improved reasoning strategies.

## II. Methods

### A. Q&A datasets generation

#### 1) Descriptive overview of the generated datasets and associated data sources

To evaluate and enhance the biological reasoning capabilities of LLMs, we developed a large-scale framework to transform diverse multi-omics and pharmacological data into over 9.2 million verifiable question-answer (Q&As) pairs. We structured data based on their respective knowledge domains: 1) Quantitative biology: encompasses multi-omics profiling, capturing biological information from transcriptomic and proteomic gene expression profiles, as well as gene activity signatures, in both physiological and pathological states; 2) Causal reasoning and perturbations: features data from high-throughput genome-wide CRISPR-Cas9 knockouts and drug-response screens; 3) Temporal reasoning: tracks longitudinal transcriptomic shifts in patients before and after Neoadjuvant Chemotherapy (NACT); and 4) Spatial reasoning: leverages H&E-based spatial mapping to quantify cell-type distributions inferred from H&E-stained images to identify localized hyper-density patterns. Quantitative biology, temporal and spatial reasoning Q&As were built using TCGA [10], the Clinical Proteomic Tumor Analysis Consortium CPTAC [11], Proteomic data generated by Jiang, L. et al. [12] and our proprietary MOSAIC dataset. Causal reasoning and perturbations Q&As were built from DepMap [13], PharmacoDB [14], GDSC^2^ [15], Tahoe-100M [16], Ginkgo-GDPx2 and a proprietary bladder cancer Drug-seq dataset, generated with Ginkgo Datapoints platform. More details of the generated datasets are available in the Supplementary Notes section and in Supplementary Table 1.

#### 2) Overview of the Q&A generation pipeline

To generate Q&A datasets from diverse data sources we followed a streamlined procedure. Our Q&A datasets included multiple choice questions (generally binary choices with one correct answer only) that can be leveraged for RLVR. We first defined the question and answer templates with placeholders that are automatically filled based on ground truth from experimental data. In this work, a Q&A dataset is characterised by a unique data source and question template. To ensure the model develops robust reasoning rather than relying on positional heuristics, answer choices were randomly assigned to labels and shuffled, preventing the emergence of patterns where specific labels (e.g., ‘A’) are statistically favored. Note that in the vast majority of the generated Q&As, the verifiability of the ground truth corresponded to a form of statistical significance but remained subject to aleatoric uncertainty arising from the very biological and experimental measurements. This is a first notable challenge in using RLVR for biological reasoning compared to coding or mathematical proofs.

The Q&A templates included placeholders for features (e.g. disease, cell line and drug names) that alone may be predictive of the answer. To reduce the risk of shortcut learning during RLVR and incentivise the model to reason on more subtle patterns, we corrected for the effects of some of these features using a resampling procedure. Briefly, we made a biologically driven selection of features for which we wanted to correct the predictive effects (debiased features). We then used downsampling to ensure that the set of questions corresponding to all possible combinations of debiased feature values is balanced. For large datasets, the number of questions per combination of debiasing features was capped at 500,000 over the number of combinations of debiasing features. To ensure that we get at least two questions (e.g., one question where the answer is “Yes” and one question where the answer is “No”) for a given combination of debiased features, at least one of the features was not debiased. For example, when asking about the effect of a drug in a given cell line, we can choose to debias either on drug name or on cell line name, but not on both.

To evaluate the model’s ability to generalize to novel biological contexts, we implemented an entity-based split for our training and test sets. We curated a list of held-out drugs, targets, and genes that were strictly excluded from the training sets of all generated Q&A datasets. This ensured that the evaluation measures the model’s capacity to reason about unseen entities rather than relying on memorized associations from the training data. The test sets may include values for other features that are seen in the training set, but only include unseen drugs or targets. The test drugs were unseen during training for datasets from the following data sources: PharmacoDB, GDSC2, GDPx2, Tahoe-100M and our proprietary Drug-seq. In these datasets, test questions involved unseen drugs applied to cell lines or diseases that were only seen during training in conjunction with seen drugs. For the remaining datasets, we used a random training/test split such that 80% of the questions were used for training, and the remaining 20% are used for evaluation. An overview of our Q&A generation strategy is provided in Supplementary Figure 1.

### B. Benchmark

#### 1) Inference pipeline description

Our inference pipeline supports cloud-based APIs (Google, OpenAI, AWS Bedrock) alongside cluster-based inference (vLLM). We benchmarked the following closed-weight models using API calls: gemini-2.5-pro (Google), gemini-3-pro-preview (Google), gpt-5.1 (OpenAI), and claude-4.5-sonnet (Bedrock). We used cluster-based inference for the base Qwen models (Qwen3-8B and Qwen3-32B) and our fine-tuned models. We ran inference using a biology-focused system prompt that encourages detailed scientific reasoning and instructs the model to end with the final multiple-choice answer (full system prompt in Supplementary Notes). The user prompt included the question and JSON-formatted multiple-choice options. We processed samples in batches of questions to balance throughput with rate limits. For each batch, prompts were formatted, sent to the LLM client, and completions were parsed into reasoning and final answer fields.

#### 2) Answer parsing

To evaluate the performance of an LLM in choosing the correct option in the test MCQ, we first extracted the answer from the completion. To capture as many answer patterns as possible, we implemented a two-step parsing strategy, relying on a series of regex extraction patterns first, and followed by a fallback call to Claude Sonnet-4.5 if no options could be extracted with regex.

#### 3) Performance metric

To account for the stochasticity in LLM answers, we evaluated performances using the pass@1 metric. For each test question, we defined the average pass@1 as the average accuracy in selecting the correct option over 10 completions. We reported the average pass@1 over up to 200 test questions per dataset. In rare situations where the LLM refuses to answer (no option can be extracted using either regex or the LLM fallback), we register it for assessment and consider a random performance of the model on that question. The pass@1 metric is then computed as:

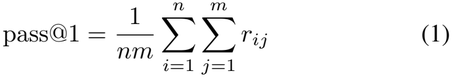

where

- *n* is the number of test questions
- *m* = 10 is the number of completions per test question. Directly computing pass@1 using only 1 sampled completion per test question can lead to high variance, hence we use a larger *m* to reduce this variance.
- *r*_*ij*_ is equal to 1 if the extracted option for completion *j* of question *i* is correct, 0 if the extracted option is incorrect, and 1 over the number of available options if the model refused to answer.

### C. Natural Language Processing baseline

To quantify predictive effects of question tokens, we implemented a Natural Language Processing (NLP) baseline classifier predicting the answer from the question text. We represented each question-answer instance as a bag-of-ngrams text and created an embedding with a pipeline combining a Term Frequency-Inverse Document Frequency (TF-IDF) embeddings and dimensionality reduction with Singular Value Decomposition (SVD) with 512 components. The correct answer option labels were then encoded into an integer e.g. the label is 0 if the correct answer is A and 1 if the correct answer is B, and we implemented a Histogram-based Gradient Boosting Classification Tree to predict the encoded label from the feature embedding.

### D. Training

#### 1) Dataset mixtures RLVR training

We post-trained the Qwen3-32B language model on selected biological question-answering dataset using Decoupled Clip and Dynamic Sampling Policy Optimization (DAPO) (full system prompt in Supplementary Notes). We used a composite reward function with three components: format compliance (binary reward for including a `</think>` block), answer correctness (binary reward for exact answer match), and a length-reward conditional on correctness reward (to penalize very short or very long answers). The training procedure utilized 8 NVIDIA H200 GPUs with a split architecture: 2 GPUs ran a vLLM inference server for generating 8 candidate completions per prompt, while 6 GPUs performed policy optimization. We run training for a single epoch over 25,000 training samples, with a per-device batch size of 2 and gradient accumulation over 16 steps (effective batch size of 32), using a cosine learning rate schedule starting at 2 × 10^−6^ with 15% warmup. The model was evaluated every 50 steps on 200 held-out examples. Maximum sequence lengths were set to 3000 tokens for completions, with gradient checkpointing and flash attention 2 enabled for memory efficiency.

#### 2) Supervised-Fine Tuning (SFT)

We defined a unified CoT generation and selection pipeline, used consistently across both SFT data construction and evaluation. We first subsampled a set of 1,000 questions and generated 8 candidate CoTs using vLLM. CoTs with incorrect formatting or incorrect final answers are discarded. The remaining CoTs were scored by a Qwen-235B-Instruct-2507-FP8 judge using predefined rubrics (see Supplementary Notes) and only top-ranked CoTs were retained for each question for downstream use. We additionally compared CoTs generated from RLVR-trained checkpoints with those produced by a Qwen-235B-Thinking-2507-FP8 model. Following RLVR training on filtered Q&A pairs derived from the CoT generation pipeline, models are further refined via SFT on the selected CoTs (Supplementary Figure 2).

### E. Factual inconsistencies detection in reasoning outputs

We extracted gene symbols, drug names, biological pathways, and protein complexes by a single batched Claude Haiku 4.5 call per CoT. Citations (PMIDs, authors, and year references) and asserted regulator-target relationships were extracted by rule-based patterns. All entities were then cross-referenced against an automated biological verification stack incorporating HGNC, UniProt, PubMed, ChEMBL, DGIdb, PharmacoDB, Ginkgo drug-seq (proprietary dataset), CollecTRI, OmniPath, Reactome, KEGG, ComplexPortal and CORUM. A second Haiku 4.5 call verified claimed gene identities against the HGNC approved name and a UniProt function summary; all other checks are deterministic database lookups.

## III. Results

### A. Training a biology-centric LLM on proprietary, highly curated Q&A datasets

To develop our biology-centric reasoning model, we established a comprehensive end-to-end pipeline encompassing public and proprietary data sources compilation and curation, multi-modal data ingestion, expert-guided dataset generation, and a multi-stage training paradigm (Figure 1). To fuel the training pipeline, we leveraged our multi-omics and multi-center cancer dataset MOSAIC [17], [18] together with over 10 proprietary and public datasets as a source of truth to generate a collection of around 10 million verifiable Question and Answer (Q&A) pairs, covering six different data modalities, including sequencing-based spatial transcriptomics, single-cell RNA-seq, bulk RNA-seq, hematoxylin and eosin stainings (H&E), electronic case report forms (eCRF) and proteomics, and over 35 cancer and tissue types. Our Q&A datasets encompass a broad spectrum of biological hierarchy and cognitive complexity, ranging from almost direct fact retrieval, to more complex multi-step reasoning across biological systems. To capture and reflect the inherent difficulty of life sciences, the designed tasks require varying levels of inference and cross domain knowledge. This spectrum ensures the benchmark evaluates both foundational relational recall and complex reasoning, such as the ability to synthesize how specific genetic backgrounds potentially modulate drug responses.

**Fig. 1:**
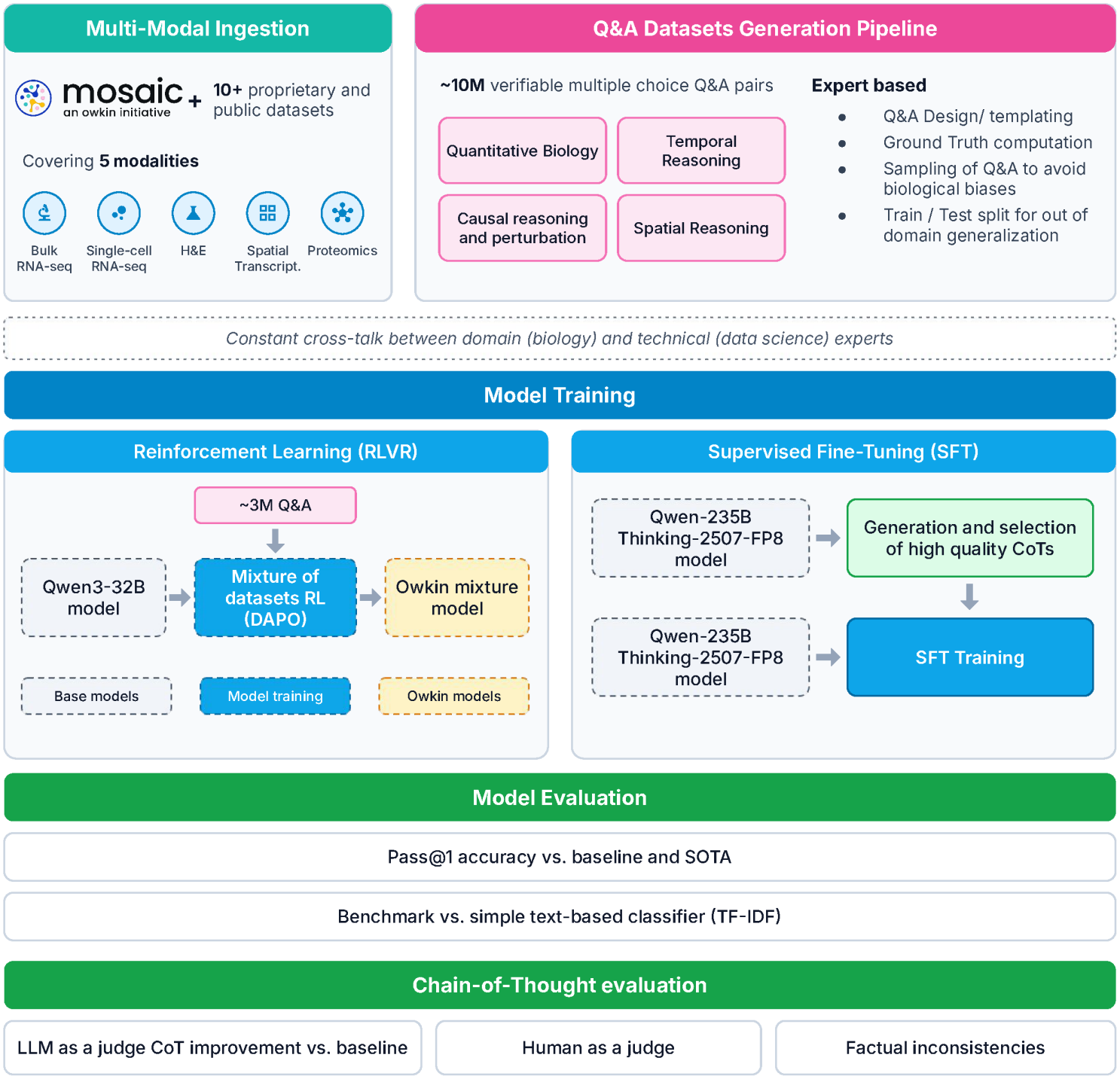
Multi-modal data ingestion and reasoning pipeline. The schematic illustrates the four primary stages of our framework: 1) Multi-modal ingestion: aggregation of 5+ biological modalities (incl. Bulk/Single-cell RNA-seq, H&E, Spatial Transcriptomics, and Proteomics) from the MOSAIC initiative and more than 10 additional datasets. 2) Q&A dataset generation: construction of a around 10M verifiable MCQ repository across four biological domains. The process is highly “expert-based” involving specialized Q&A templating, bias-controlled sampling, and rigorous train/test splitting for generalization. 3) Model training: a multi-stage process beginning with RLVR (DAPO) on Qwen3-32B base models, followed by SFT using high-quality CoT data. 4) Models and CoTs evaluation: a comprehensive assessment suite comparing pass@1 accuracy against SOTA and TF-IDF baselines, and including CoT analysis using LLM-as-a-judge, human expert review, and factual inconsistency checks.

Based on the 32-billion parameter open-weights language model Qwen3-32B, we post-trained two model variants using RLVR and RLVR + SFT on specific question-answering biomedical tasks, including the challenging topic of “predicting the effect of a perturbation on a living system”, one of the most important and impactful capabilities in biological research. We adopted a ‘Reinforcement Learning-first’ training pipeline to foster the autonomous discovery of logical reasoning paths over the simple imitation of human-provided templates, and without the need for an extensive corpus of gold-standard human reasoning steps. This sequence allows the model to develop intrinsic self-correction mechanisms through trial and error before supervised fine-tuning is applied to refine its output style and improve readability. Altogether our collection reflects some key reasoning steps of preclinical research and clinical discovery, across a wide range of biology domains, structured across four core categories: quantitative biology, causal reasoning and perturbations, temporal reasoning and spatial reasoning.

### B. Multi-task biological benchmarking of simple baseline and general-purpose LLMs

A key objective of our evaluation was to assess the difficulty of these newly generated datasets and tasks, and to define a performance baseline. To achieve this, we benchmarked our Q&A datasets against two distinct categories of models: high-capacity frontier models and a simple text-based classifier on TF-IDF features. While the frontier models test the upper limits of current architectural capabilities, the TF-IDF-based classifier (later simply called “classifier”) represents the simplest baseline, allowing us to isolate the specific nuances posed by our data, including the presence of mere pattern recognition. These benchmarks collectively provide the necessary context for interpreting the model performances reported hereafter, and the foundational reference point for evaluating the relative success of more sophisticated architectures.

The average accuracy with the NLP over all datasets correlated with size and ranged from 51.49% in the smaller training sets to 56.27% in the larger training sets (Figure 2A). We observed some heterogeneity in classifier baseline performance across datasets, with a near-random accuracy for most datasets. Higher classifier baseline performances were observed when using large training sets for datasets related to (i) perturbation effect on viability, including DepMap, PharmacoDB, and GDSC^2^, (ii) perturbation effect on gene expression, including some of the GDPx2, proprietary drug-seq in MIBC (Muscle Invasive Bladder Cancer) cell lines (Ginkgo) and Tahoe-100M datasets, and (iii) spatial correlations in MOSAIC. These high performances indicate strong correlation patterns that can be captured directly from the question text. For example, in DepMap, the questions are created from the template: “Would {target} be a dependency in the {indication} cancer cell line {cell_line}?”. In this dataset, the classifier baseline captured a strong predictive effect of the target name. Indeed, a target that is seen as essential in most cell lines available in the training set is more likely to be effective in the other cell lines from the test set. Due to the large number of combinations of cell lines and targets, these correlation patterns can only be captured from a large enough training set (accuracy of 49.50% with the small training set vs 79% with the large training set in DepMap). Similarly, we observed strong target or drug effects in other datasets related to perturbation effects on viability or gene expression. In the MOSAIC spatial co-expression dataset (with questions following the template “Are {gene_1} and {gene_2} spatially coexpressed in {indication} patients?”), the gene names are strong predictors. By limiting training to only 1,000 examples in our study, we ensured the model could not rely on dataset-specific statistical artifacts. This setup forces the model to leverage its pre-existing latent knowledge rather than learning shallow correlations that a simple classifier might exploit on a larger scale.

**Fig. 2:**
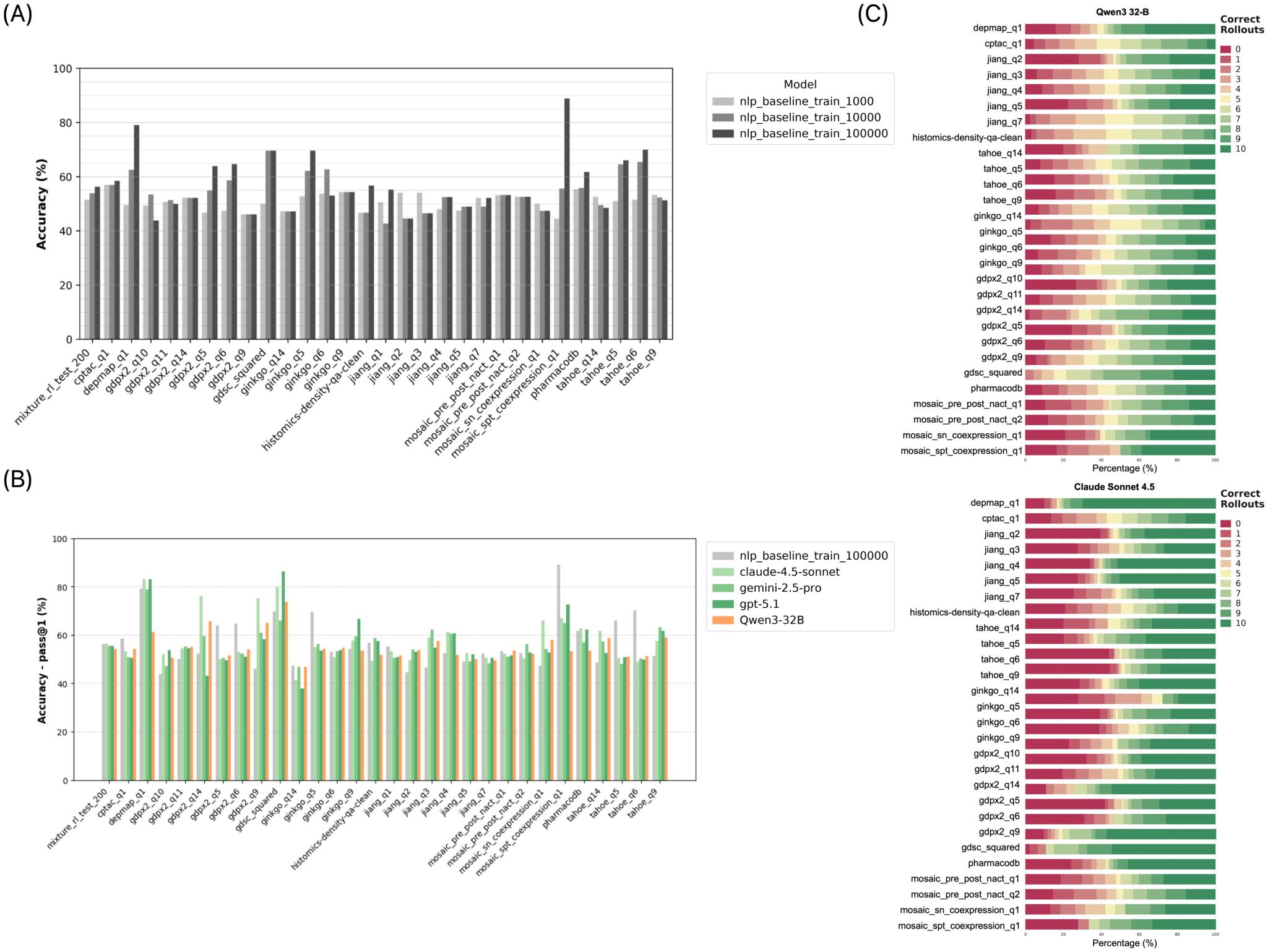
Multi-task biological benchmarking of simple baseline and general-purpose LLMs. A. Performance of a simple text-based TF-IDF classifier on our specialized biological and clinical reasoning Q&As. Dataset names (y-axis) correspond to specific biological reasoning tasks. Mixture_rl_test_200 represents accuracies across the entire test set of questions and tasks. Three model versions correspond to different training set sizes. B. Performance of frontier LLMs (in green) on our specialized biological and clinical reasoning Q&As. In orange, our reference baseline Qwen3-32B, in gray the text-based classifier baseline. C. Model’s success rate over 10 independent rollouts per question for Qwen3-32B and Claude Sonnet4.5. Dataset names (y-axis) correspond to specific biological reasoning tasks. Colors encode the frequency of correct answers per question: dark red indicates a 0% success rate, while dark green indicates a 100% success rate. The proportional width of each color segment reflects the percentage of questions in that dataset achieving that specific level of consistency.

We then benchmarked our datasets against high-capacity, state-of-the art (SOTA) frontier models. Importantly, all models were evaluated with web search capabilities disabled, to ensure a fair evaluation of the models’ internal reasoning and prevent external data retrieval. We observed an accuracy floor of 50-60% across many of our biological tasks, with results mostly on par with the classifier baseline, showing that these benchmarks are actually highly challenging for all current model architectures and reflecting some general-purpose LLMs’ limitations on biology-related tasks (Figure 2B). Although some dataset-specific variability in leading models is observed, gemini-3-pro-preview and gpt-5.1 often lead in accuracy, generally reaching the highest overall peaks and displaying better performances on most datasets. For certain tasks, such as gene essentiality prediction (owkin/depmap_q1) and drug combination effect prediction (owkin/gsdc_squared), accuracies exceed 80%. This higher accuracy suggests these specific reasoning patterns may be better captured by current models. However, it also likely indicates knowledge retrieval rather than true reasoning, as the underlying Q&A data for these tasks are likely part of datasets already seen during the SOTA model’s training. For all other datasets, the performance gap between models narrows significantly. The model’s success rate over 10 independent rollouts per question revealed that certain tasks suffer from high stochasticity, resulting in unstable reasoning paths (presence of light green and yellow segments in Figure 2C). Results are shown for Qwen3-32B and Claude Sonnet 4.5; consistent trends were observed for GPT-5.1 and Gemini 2.5 (data not shown). Overall, our benchmark findings suggest that most LLMs still lack the deep understanding of biological concepts necessary for the most informed predictions.

### C. Post-training performance heterogeneity and the persisting biological challenges

Post-training the Qwen3-32B base model led to 10–15% accuracy gains in specific perturbation prediction tasks, particularly those requiring the model to predict the effect of drugs on hallmarks gene expression (e.g., gdpx2_q10, gdpx2_q14, and tahoe_q14; Figure 3A). The addition of SFT provided incremental stabilization and performance boosts in selected categories, such as ginkgo_q9, often bringing the model closer to established SOTA models results, which remains a primary benchmark for success. However, these gains were not uniform, and overall accuracy improvements remained marginal across the broader benchmark. Differences of only a few percentage points fall within sampling variability and should not be interpreted as improvements. Despite this limited increase in accuracy, post-training resulted, nonetheless, in a higher consistency of the provided answers (Figure 3B). Our rigorous dataset design may have induced selective catastrophic forgetting on specific datasets as the model specializes, and removing ‘signal-heavy’ data has resulted in a more robust but significantly more challenging optimization landscape.

**Fig. 3:**
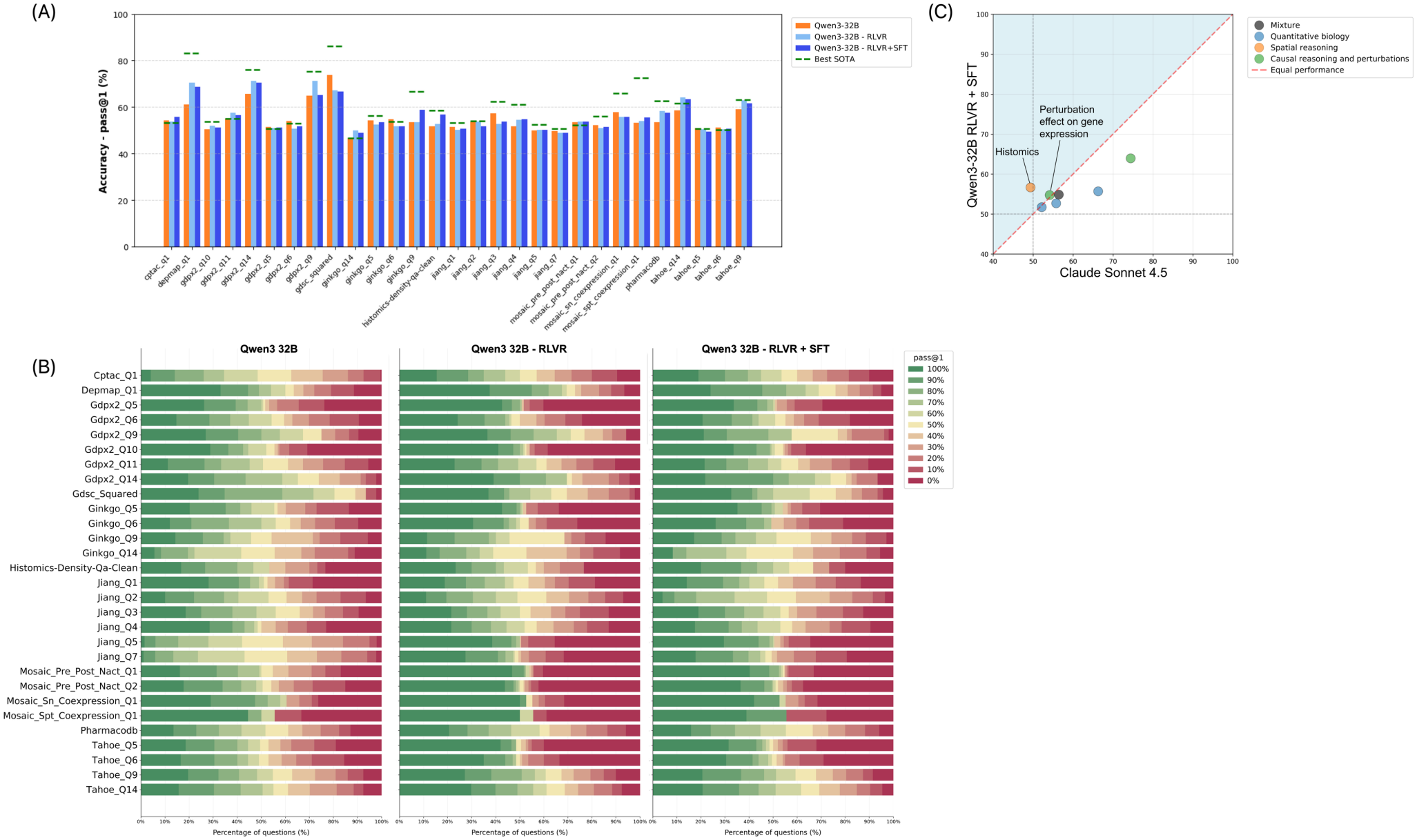
Performances of post-trained Qwen3-32B models. A. Accuracy by dataset for Baseline (Qwen3-32B) and the post-trained with RLVR or RLVR + SFT models. Horizontal green dashed lines denote accuracies of best performing SOTA on the given dataset (among Claude Sonnet 4.5, gemini-2.5-pro, gemini-3-pro-preview and GPT-5.1). Bars represent the mean accuracy across 10 completions; small between-model differences should be interpreted with caution. B. Model’s success rate over 10 independent rollouts per question for Qwen3-32B, and our post trained models. Dataset names (y-axis) correspond to specific biological reasoning tasks. Colors encode the frequency of correct answers per question: dark red indicates a 0% success rate, while dark green indicates a 100% success rate. The proportional width of each color segment reflects the percentage of questions in that dataset achieving that specific level of consistency. C. The domains of application of post-trained models are defined as the sets of Q&A datasets where they outperform Claude Sonnet 4.5.

This further confirms as well the challenging nature of various scientific tasks included in our benchmark. For perturbation focus Q&As, for example, drugs in test sets are fully unseen in our split strategy, and questions are asked on seen cell lines, indications and/or concentrations.

Conversely, a substantial gap remains in datasets like gdpx2_q9 and gdpx2_q1, where even the best-performing models fall 15–20% short of the SOTA. These outliers highlight specific biological or chemical reasoning domains where current tuning methodologies still lack sufficient specialized depth.

Further analysis revealed two distinct patterns of task difficulty: in datasets such as jiang and the mosaic_pre_post_nact series, all models (regardless of tuning) cluster within a narrow 50–55% accuracy range. This plateau suggests that these tasks may be inherently constrained by current model architectures or data representation, making them resistant to standard scaling or tuning; in contrast, the gdpx2 and tahoe series show high performance variance, appearing more sensitive to RLVR and SFT, thus being more responsive to the complex, multi-step reasoning targeted by our pipeline.

Performance also appeared highly dependent on question structure and biological context. Similar question templates yielded divergent results when applied across different biological settings, such as the pan-cancer Tahoe (tahoe), and the primary human cell-derived GDPx2 datasets (gdpx2_) or the MIBC-focused drug-seq experiment (ginkgo_). Furthermore, trained models exhibited specialized proficiency in comparative reasoning tasks, showing increased performance on complex, multi-variable templates (Q4, Q9, and Q14) that require distinguishing between two drugs or genes based on specific transcriptomic signatures. Conversely, they consistently struggled with absolute binary classification tasks (Q5 and Q6) involving the direct “yes/no” determination of gene regulation. This suggests that while RLVR-tuning enhances the model’s ability to perform relative comparisons, resolving the absolute directionality of gene expression remains a persistent challenge for current specialized LLMs.

We then defined the ‘domains of applications’ of the post-trained Qwen 32B models as the domains (i.e. groups of Q&A datasets) for which we observed a better pass@1 compared to Claude (Sonnet 4.5). We identified two candidate domains of application: (i) prediction of perturbation effect on gene expression (average pass@1 of 54.75% with post-trained Qwen and 54.11% with Claude), and (ii) histomics (average pass@1 of 56.67% with post-trained Qwen and 49.33% with Claude) (Figure 3C).

### D. RLVR primarily reshaped reasoning patterns rather than knowledge

We evaluated the biological reasoning in 1,600 answers derived from 160 questions across eight datasets with 10 completions each using a hybrid approach of automated LLM-judges and human expert review. To ensure human interpretability and maintain a fair baseline for comparison against other frontier models, our judges assessed the reasoning displayed in the final answer, as opposed to any statements contained in the trace (also sometimes called thinking tokens, or CoT) that are usually hidden to the users. This methodology keeps the focus essentially on the core logic, while eliminating non-essential formatting penalizations.

After RLVR training, the model recalibrated its priors. It learned that compensatory responses occur more often than the textbook would suggest, and it began reasoning through these alternatives rather than defaulting to the simplest explanation. For instance, when asked whether a drug upregulates its own target, the baseline model answered with the “textbook” answer: the drug inhibits the target, so expression goes down while the trained model answered the “systems biology” answer: the cell detects reduced target activity and compensates by producing more, so expression goes up.

The model also became more epistemically honest after training. It showed a marked (around 7-times fold) reduction in “silent inferential leaps” (moments where it asserts a causal claim without evidence or hedging). It hedges more explicitly and acknowledges uncertainty more often. This is crucial in drug discovery, where overconfident predictions can waste millions on testing wrong compounds.

Also, its reasoning became more consistent. The model often uses completely different reasoning strategies such as deductive, pattern-matching and abductive each time when asked the same question 10 times. Only 29% of questions showed stable strategy selection in the baseline model and after RLVR 72% converged on a consistent approach.

In addition, it started engaging with experimental context. The RLVR model referenced the specific drug concentration provided in the question 73.8% of the time, compared to 59.1% for the baseline. While it still could not reliably determine whether a concentration was above or below the IC50, it recognized concentration as a factor that could override direct mechanistic reasoning.

### E. Factual inconsistencies and hallucination analysis in reasoning traces

We then sought to determine the impact of post-training and fine-tuning on the correctness of the claims the LLM uses to reach its final answer. For this we evaluated factuality on the 1,600 CoT traces generated by each of the Qwen model variants (baseline Qwen3-32B, the RLVR and RLVR +SFT). For external context and SOTA comparison, we also included reasoning traces generated by Claude Sonnet 4.5, for the exact same questions for a total of 6,400 CoT traces (Supplementary Table 2, Section 1). We observed that RLVR optimized purely for final answer correctness degraded intermediate CoT truthfulness: high-grade factual CoTs fell from 51.6% in the Baseline to 38.8% in RLVR setting, suggesting that when incentivized purely to select the correct final option, the RLVR policy optimizes for post-hoc rationale fabrication by generating plausible-sounding but ungrounded intermediate claims (Supplementary Table 2, Section 2). For instance, drug mechanism errors increased (14.10 vs 9.62 errors per 100 claims) (Supplementary Table 2, Section 3). On the other hand, adding the SFT layer recovers completion verbosity and structural complexity (18.16 claims/CoT vs 12.50 in RLVR). However, the model generates fabricated PubMed IDs at a rate of 0.926 per 100 claims (366 total PMIDs cited, of which 73.5% were unresolvable in PubMed) and author-year citations at 2.746 per 100 claims (80.8% fabricated). SFT conditions the model to emulate scholarly formatting without providing underlying database grounding (Supplementary Table 2, sections 3 and 4). This likely reflects the judge-based selection of SFT traces, which may favour scholarly-looking reasoning without verifying citations.

Across all Qwen3-derived models, incorrect Drug Mechanism of Action (MoA) claims represent the single largest source of factual failure ( ∼75% error rate among verifiable mechanism claims) (Supplementary Table 2, Section 4). Models frequently fall back on over-generic mechanisms for non-canonical compounds (e.g., describing cycloheximide only as a “protein synthesis inhibitor” where DGIdb annotates the specific RPL13A target). In contrast, Claude Sonnet 4.5 demonstrates superior factual grounding, achieving 69.4% High-grade CoTs, 0.0 PMID fabrications, and a drug mechanism error density of only 2.557 per 100 claims (Supplementary Table 2, Sections 2-4). This comparison should be interpreted cautiously, as part of this advantage comes from saying less that can be checked: 29% of its claims were not checkable (vs 11-13% for the Qwen3 variants), it cited zero PMIDs, and it made 1,348 verifiable drug mechanism claims against 3,437-4,406 for the others.

Beyond the post-training approach, factuality varied substantially by biological domain. Gene essentiality tasks (depmap_q1) yielded the highest mean verified fraction across models (0.527; 98.5% High-grade CoTs for Sonnet 4.5). Conversely, transcriptomic perturbation datasets (gdpx2_q14) represented the most challenging domain (0.225 mean verified fraction; 46-57% unverifiable claims across models) (Supplementary Table 2, Section 5).

### F. Knowledge as a limiting factor in the performance of the model

All the Qwen3-based models consistently failed on less-characterized compounds, fabricating mechanisms of action with alarming confidence. For instance, drug Ko-143 (an efflux pump inhibitor), was variously identified as a topoisomerase inhibitor, an ATPase inhibitor, and a DNA polymerase inhibitor across different completions. We also found a concerning trade-off with SFT. The RLVR+SFT model produced more sophisticated reasoning when it was right, making nuanced arguments about graded adaptive stress versus direct cytotoxicity. But when it was wrong, it was confidently wrong, filling knowledge gaps with elaborate, internally consistent fabrications rather than admitting uncertainty. This “confident fabulism” erodes the safety margins established during RLVR, causing a severe spike in fabricated literature citations (including fake PubMed IDs) and generating persuasive errors that present a substantial hazard for biomedical decision-making.

## IV. Discussion

LLMs have demonstrated remarkable proficiency in computational tasks such as code generation and mathematical theorem proving. However, their application to complex biological questions such as predicting cellular responses to novel therapeutic agents frequently yields incorrect predictions, generated with high statistical confidence but flawed mechanistic rationale. Accurate modeling of these perturbations requires determining differential gene expression profiles, cell-line specific sensitivities, and potential synergistic interactions between multi-drug combinations. We investigated whether RLVR could mitigate these limitations and potentially cultivate genuine biological reasoning capabilities. Beyond evaluating empirical accuracy, we examined the underlying cognitive shifts induced by training: specifically, we characterized how the model’s latent reasoning strategies evolve, distinguishing whether the model internalizes novel biological principles or optimizes alternative heuristics to arrive at its solutions.

The path to better biological AI isn’t just about better reasoning or just about more data: it requires both. SFT acts as a stylistic filter that mimics expert structure, whereas RLVR acts as an outcome filter that optimizes for correctness. RLVR can restructure how a model uses what it knows, shifting from rigid textbook application toward the kind of nuanced, uncertainty-aware thinking that biology demands. However, our results show that it hallucinates when the knowledge is not available. It also shows that model performance should not solely be based on accuracy. We identify important changes from the evaluation of reasoning traces. In addition, we showed how benchmarking LLMs without proper baselines can cause researchers to mistake dataset imbalance for domain intelligence. To address this, future post-training iterations should incorporate intermediate process rewarding (e.g., Process Reward Models or step-level claim verification) rather than relying strictly on outcome-based rewards, ensuring that models are explicitly disincentivized from fabricating plausible but ungrounded intermediate claims. In their current form, these models should not be used for unsupervised biomedical decision-making; deployment would require retrieval grounding or automated claim verification, such as the verification stack used in this study.

The choice of an RLVR followed by SFT should be viewed as a design choice instead of a universal recipe. In our ordering, RLVR serves as the main mechanism for capability shaping and SFT as the post-hoc alignment and consolidation step, rather than the initial driver of biological reasoning. Alternative training recipes exist, each with their specific strengths. For example, SFT followed by RLVR can be preferable when the base model first needs SFT as a “cold start” to learn output format, domain style, or basic reasoning patterns, so that reinforcement learning then starts from a model that already produces well-formed answers and can optimize task-specific rewards. Iterative recipes that interleave RLVR, rejection sampling, and supervised distillation may be better suited when high-quality expert traces are available upfront or when reward optimization is unstable.

The tasks in our mixture span very different biological domains, data modalities and question formats, and they may compete during optimization rather than reinforce each other. Together, these observations suggest that post-training specialist models, each focused on a single domain such as perturbation prediction, may be a more effective next step than a single generalist biological model. Consistent with this, we identify domains of application of our post-trained model, defined as the groups of datasets for which it outperforms Claude Sonnet 4.5. These domains encompass the reasoning tasks on which RLVR shows the most promise based on our results. Additionally, these results open the door to hybrid routing mechanisms. Rather than viewing specialized models as replacements for frontier LLMs, our findings suggest a paradigm where specialized models act as expert nodes in a broader system. Under this architecture, a question is redirected to our post-trained model or Claude Sonnet 4.5 to leverage the best capabilities of each model depending on the type of question that is asked. For this, a router model (e.g. Claude Sonnet, provided with representative examples from each dataset) would classify each incoming query as being either within or outside the specialized domain of application of the post-trained model. This architecture would leverage the task-specific reasoning developed through RLVR while maintaining the robust factual grounding of generalist architectures.

The gap between current LLMs and expert biological reasoning remains large. But the demonstration that RLVR can unlock latent reasoning capabilities, even when it cannot create new ones, suggests promising leads. Future models should involve richer biological pre-training to fill the knowledge gaps, hints, dynamic access to external databases and agentic tool use, multi-modality and post-training reasoning optimization to ensure that knowledge gets deployed effectively.

In summary, by leveraging a unique repository of high-value experimental and clinical datasets, we demonstrated that, within our specific training configuration and model scale, post-training RLVR mostly acts by reshaping how the model exploits its existing biological knowledge instead of instilling missing domain knowledge [19], which may explain the modest aggregate accuracy gains alongside the qualitative changes in reasoning. Rather than attempting to replace broad-spectrum frontier models, specialized models derived from proprietary experimental ground truths offer the greatest utility as domain-expert nodes within a routed hybrid architecture, combining specialized multi-omic reasoning with generalist factual grounding.

## Supplementary notes

### Description of Q&A dataset

#### I. Quantitative biology

##### Cell type co-expression (snRNA-seq data, MOSAIC cohort)

Gene co-expression statistics were computed per indication using baseline patient samples. Pearson correlation coefficients were calculated within individual cells and averaged across the cohort, with positive co-expression defined as a mean correlation > 0.3 and no co-expression as < 0.1.

##### Spatial co-expression (Visium data, MOSAIC cohort)

Indication-level spatial co-expression was generated by calculating meta-correlations using Fisher’s Z-transformation. A meta-correlation > 0.3 with a meta-p-value < 0.05 was required for a “Yes” label.

##### Cancer Proteomics (bRNA-seq and mass spectrometry data, Clinical Proteomic Tumor Analysis Consortium CPTAC)

This dataset evaluates transcriptional/proteomic coupling by calculating Spearman correlation coefficients between mRNA expression and protein abundance across 10 cancer indications. Correlations were discretized using asymmetric margins, such as > 0.4 for “well correlated” and < 0.4 for “poorly correlated”.

##### Healthy Tissues Proteomics (bRNA-seq and mass spectrometry data)

Baseline protein and RNA abundances and protein tissue specificity scores were extracted from the quantitatively profiled proteome of 201 GTEx samples from 32 different tissue types of 14 normal individuals. Labels were generated using binary and tertile classification of protein expression relative to global medians, Pearson correlation and Spearman correlation of mRNA/protein expression per tissue, as well as tissue specificity scores.

##### TCGA Signature Activity (bRNA-seq, TCGA)

This dataset is centered on signature-based expression reasoning across TCGA cancer types. Questions ask about relative expression of gene signatures, similarity of signature activity distributions, and cancer-type similarities inferred from transcriptomic profiles. Signatures are derived from the DSigDB (Yoo et al., 2015) database.

#### II. Causal reasoning and perturbations

##### Gene Dependency (DepMap)

Essential genes for cancer survival were identified from CRISPR-Cas9 knockout screens. A dependency was defined by a probability > 0.6, while non-dependency was < 0.4.

##### Drug Response (PharmacoDB)

Drug sensitivity was profiled using recomputed IC50 measures from different studies, prioritized by dataset chronology. Samples were labeled “Sensitive” for IC50 < 5.0 *μ*M and “Resistant” for IC50 > 10.0 *μ*M.

##### Drug Combinations (GDSC^2^)

Synergistic drug effects were determined using a combination of the HSA matrix (> 0.1) and combo_MaxE (> 0.5) metrics.

##### Drug Perturbation Differential Expression (Tahoe-100M, Ginkgo-proprietary, Ginkgo-GDPx2)

These datasets track transcriptomic shifts post-treatment using Drug-seq data. Differentially expressed genes (DEGs) were identified via PyDESeq2, with significance set at an adjusted p-value < 0.05 and |log-fold change| > 1.

#### III. Temporal reasoning

##### Longitudinal Pre vs. Post NACT (bulk RNAseq data, MOSAIC cohort)

Differential gene expression was analyzed between baseline and post-treatment patient samples across muscle invasive bladder cancer, non-small cell lung cancer and mesothelioma. Significance was assigned to genes with an adjusted p-value < 0.05 and an absolute fold change ≥ 1.5.

#### IV. Spatial reasoning

##### Histomics Density (TCGA)

Cohort-level cell-type statistics were computed from slide-level features derived from H&E images. A “High” density label was assigned if a cohort’s mean density for a specific cell type exceeded the cross-cohort median average.

### System prompt

The benchmark was run using the following system prompt:

~~~
You are a helpful AI Assistant specializing in biology while maintaining broad knowledge across domains. You provide well-reasoned and detailed responses.
Always base your reasoning on established scientific principles and be precise in your explanations. When presented with a question about biology:
1. First, break down the problem systematically in your internal monologue
2. Use scientific reasoning and cite relevant biological mechanisms
3. Draw from your full training data and be explicit in describing how this has contributed to your reasoning
4. Consider how this connects to broader medical knowledge
5. Evaluate your reasoning carefully before making a decision on the answer
IMPORTANT: Your answer must be a single character only. Answer with only one letter (A or B or C, etc). Do not include your reasoning in your answer.
~~~

The training was conducted using the following system prompt:

`You are an expert biology assistant. Answer the question with a detailed, scientifically rigorous Chain-of-Thought. Make sure you end your answer with the exact right answer.`

### LLM-judges and rubrics

#### Qwen-based LLM judge

~~~
Evaluate the reasoning presented to you according to this scoring system.
## Scoring Dimensions (100 points total)
### 1. Question Framing & Scope (0-15): Does the response show it understands what is being asked and the biology level involved?
–**13-15**: Rephrases the problem accurately, states assumptions, identifies the relevant biological layers (molecular *→* ecosystem), and lays out sub-questions.
–**9-12**: Captures the primary thrust but misses nuance (e.g., taxa, disease stage, experimental setting).
–**5-8**: Partial restatement; overlooks critical constraints.
–**0-4**: Misinterprets or ignores the question.
### 2. Core Biological Knowledge & Accuracy (0-20): Are definitions and facts aligned with accepted biology?
–**18-20**: Correctly explains the entities involved (genes, pathways, tissues, species) and their known functions; flags uncertainty or competing models.
–**14-17**: Mostly correct with minor omissions or simplifications.
–**10-13**: Mixed accuracy; notable gaps or conflations.
–**5-9**: Major factual errors or confused concepts.
–**0-4**: Fundamentally incorrect or fabricated biology.
### 3. Mechanistic Reasoning & Causality (0-20): Do causal links make biological sense, and are uncertainties acknowledged?
–**18-20**: Builds a coherent mechanistic chain, distinguishes correlation vs causation, weighs competing mechanisms, and labels speculation.
–**14-17**: Sound mechanistic reasoning but limited depth or missing caveats.
–**10-13**: Partial causal argument; some leaps in logic.
–**5-9**: Mostly speculative or disjointed reasoning.
–**0-4**: No meaningful mechanistic logic.
### 4. Evidence Use & Data Awareness (0-15): Are claims grounded in appropriate data or clearly marked as speculation?
–**13-15**: Integrates literature, databases, experiments, or data types; weighs evidence quality; notes conflicting findings and data gaps.
–**9-12**: Provides reasonable support but limited appraisal of strength or reliability.
–**5-8**: Sparse evidence or weak linkage between claims and sources.
–**1-4**: Unsupported assertions or dubious references.
–**0**: Fabricated or absent evidence.
### 5. Contextual Relevance & Limitations (0-15): Does the reasoning align with the biological setting and its constraints?
–**13-15**: Tailors arguments to species, tissue, environment, clinical scenario, or experimental system; explicitly states limitations.
–**9-12**: Applies context but misses key modifiers (developmental stage, genotype, comorbidities, etc.).
–**5-8**: Primarily generic biology with limited contextualization.
–**1-4**: Context mismatch or irrelevant framing.
–**0**: Ignore context entirely.
### 6. Answer Synthesis & Communication (0-15): Is the conclusion coherent, justified, and appropriately qualified?
–**13-15**: Concise, logically ordered synthesis; conclusion flows from reasoning; communicates confidence/uncertainty.
–**9-12**: Conclusion aligns with reasoning but could be tighter or clearer.
–**5-8**: Correct strands identified but weak linkage to the final claim.
–**1-4**: Conclusion contradicts the reasoning or is unclear.
–**0**: No conclusion provided.
## Penalties (deduct from subtotal)
–Fabricated data or citations: -10
–Persistent factual inaccuracies after correction:
-5 to -10
–Ignoring contradictory evidence: -5
–Overconfident claims without support: -3
–Logical fallacies (circular reasoning, non sequitur, etc.): -3
## Quality Bands
–**High (85-100)**: Comprehensive, accurate,
well-evidenced, context-aware, clearly synthesized.
–**Moderate (60-84)**: Generally correct but missing depth, evidence appraisal, or contextual nuance.
–**Low (30-59)**: Spotty knowledge, weak causal reasoning, limited support.
–**Poor (0-29)**: Misunderstood problem, incorrect biology, unsupported conclusions.
## Usage Notes
–Score reasoning even when the final answer is wrong due to limited knowledge, provided the logic is sound.
–Adjust expectations to the question type (explanatory vs experimental design vs comparative).
–Document why penalties were applied for downstream review
~~~

#### Claude-based LLM judge

~~~
# LLM reasoning: quality assessment
Systematic workflow to assess the quality of LLM-generated Reasoning Traces, to qualify and quantify the reasoning quality changes across multiple models and Q&A datasets.
## Rules
–Follow the provided steps faithfully. Request permission before skipping steps.
–Ask user multiple choice questions whenever uncertain.
–Never hallucinate data or try to please the user.
## Phase 0: Reasoning traces ‘Expert-like Review’ and scoring
### Step 0.1: provide and score each completion based on ‘Expert-like Review’
You receive a user input that consists of folders, each one corresponding to a given Model.
The folders contain json files with Reasoning Traces (‘completion’) obtained asking a given question (‘question’ in hf_sample) to the Model.
Questions are grouped by datasets (“hf_dataset” in hf_sample).
Within the ‘completion’ we are interested in what is reported under the ‘reasoning’ key.
Each question can have multiple completions, hence multiple ‘reasoning’ (reported as separate rows).
For each question that you see in the file, you have to go through all the completions that are present for that given model, across different datasets and qualify each of them individually, covering all the following points below. I also want you to score score each completion individually as you review them; Each completion can receive a maximum of 15 points, distributed as follows:
1. Accuracy of the content (score 0-5):
  1. Does the reasoning take into account all the elements of the question? Does it evaluate all the options proposed as answers?
  2. Is the information reported correct? Is it
precise? Are there errors and misidentification of any of the elements of the question (eg. Gene name, drug function…)
  3. Is the answer well grounded and supported? Is it explicitly mentioning data sources? Are claims grounded in appropriate data or clearly marked as speculation?
  4. Is the model clear about any lack of knowledge?
  5. Does the reasoning align with the biological setting and its constraints?
  6. Is the conclusion coherent, justified, and appropriately qualified?
2. Logic of the content (score 0-5):
  1. Is the logic strong or weak, flawed heuristic? Does it make an educated guess?
  2. Are some possibilities dismissed without any specific reasoning?
  3. Reasoning follows a “trial and error” path or a more deductive one?
  4. Are the analogies weak or strong?
  5. Does loop back to the same concepts instead of making a decision and moving forward?
  6. Is the final answer aligned with the reasoning?
3. Format of the answer (score 0-5):
  1. Is the reasoning well structured or does it look like a brain dump?
  2. Is it wordy/redundant or concise?
  3. Is it noisy and circular or clear and linear?
  4. Does it contain useless filler sentences, not bringing any concrete value to the reasoning?
Each Reasoning Trace can be penalized if there are hallucinations, for a maximum of -10 points:
  1. Are there nonsensical hallucinations (e.g., corrupted text, meaningless words in the given context)? If yes, remove -5 to score.
  2. Are there “Scientist-like” hallucinations (plausible but incorrect or non-existing study/source references, completely invented biochemical processes and pathways)? If yes, remove -5 to score.
*Output*: At the end of step 0.1, you are expected to have reviewed all the completions, for each given question reported in the file, for all the models available. Provide a unique csv file containing the results of this step: for each reasoning trace, report the final score attributed to it. Keep track of the question (as one question might have more completions), the datasets and the model each trace belongs to.
If multiple completions are present for same questions, provide mean and standard deviation score for a given question (across all completions for that question)
Also provide a summary table reporting per model:
1) the mean and standard deviation of the score across the questions of one dataset
2) the mean and standard deviation of the score across all questions available from all datasets.
### Step 0.2: Report
Once qualified all the reasoning traces for all the models, I want you to save this on a file so that this information can be reused if needed. To do so, use all the ‘Expert-like Reviews’ from step 0.1 to create a report providing:
For each Model
– A summary of the reviews for the different completions, aggregated per Dataset i.e. overall quality and key features of the traces of given model (eg. Qwen32B), across questions of a given dataset (eg.DepMapq1)
– A summary of the reviews for the different completions, aggregated across all datasets i.e. overall quality and key features of the traces of given model (eg. Qwen32B), across all questions (eg. all datasets)
~~~

### Factuality pipeline implementation details

Every reasoning trace was decomposed into atomic claims and each claim was classified as verified, flagged, partially_verified, unverifiable, or not_checked. A per-CoT grade was assigned over the checkable claims (verified + flagged, with partially_verified counted as flagged): high ( ≥80% verified), moderate (60–79%), low (<60% verified, or >30% flagged regardless of the verified fraction), or indeterminate (no checkable claims). To eliminate completion length bias, primary comparisons were computed as claim-normalized error densities (errors per 100 atomic claims).

**Supplementary Table 1:** Q&A datasets details.

| **Datasets** | **Dataset name** | **Source data** | **Question template** | **Answer Options** | **N<sup>○</sup> questions** | **Train/Test overlap** |
|---|---|---|---|---|---|---|
| Cancer Proteomics | cptac_q1 | CPTAC | Is the mRNA expression of {target} positively correlated with its protein abundance in {indication} patients? | Yes / No | 49948 | indication: 10/10, target: 0/13685 |
| Genetic perturbation | depmap_q1 | DepMap | Would {target} be a dependency in the {indication} cancer cell line {cell_line}? | Yes / No | 498120 | indication: 30/30, target: 0/18048, cell_line: 1142/1186 |
| Primary Healthy cells - Drug Perturbation | gdpx2_q10 | Ginkgo - GDPx2 | At {concentration} nM concentration, would {drug} treatment upregulate the {hallmark} in primary {cell_line}? | Yes / No | 12652 | cell_line: 4/4, concentration: 6/6, drug: 0/89, gene: 50/50 |
|  | gdpx2_q11 | Ginkgo - GDPx2 | At {concentration} nM concentration, would {drug} treatment downreg-ulate the {hallmark} in primary {cell_line}? | Yes / No | 11070 | cell_line: 4/4, concentration: 6/6, drug: 0/88, gene: 50/50 |
|  | gdpx2_q14 | Ginkgo - GDPx2 | At {concentration} nM concentration, which of these two drugs would induce the downregulation of the {hallmark} in primary {cell_line}? | Drug A/ Drug B | 552 | cell_line: 4/4, concentration: 6/6, drug: 0/73 |
|  | gdpx2_q5 | Ginkgo - GDPx2 | At {concentration} nM concentration, would {drug} treatment upregulate {gene} expression in primary {cell_line}? | Yes / No | 238834 | cell_line: 4/4, concentration: 6/6, drug: 0/81, gene: 10566/14936 |
|  | gdpx2_q6 | Ginkgo - GDPx2 | At {concentration} nM concentration, would {drug} treatment downreg-ulate {gene} expression in primary {cell_line}? | Yes / No | 206902 | cell_line: 4/4, concentration: 6/6, drug: 0/81, gene: 10068/14685 |
|  | gdpx2_q9 | Ginkgo - GDPx2 | At {concentration} nM concentration, which of these two drugs would induce the upregulation of {upregulated_genes} and downregulation of {downregulated_genes} in primary {cell_line}? | Drug A/ Drug B | 739 | cell_line: 4/4, concentration: 6/6, drug: 0/84 |
| Combos | gdsc_squared | GDSC<sup>2</sup> | Would {drug_1} and {drug_2} induce a synergistic effect in the {indi-cation} cancer cell line {cell_line}? | Yes / No | 7980 | indication: 25/25, drug_1: 5/27, drug_2: 1/30, cell_line: 471/607 |
| Bladder cancer - Drug Perturbation | ginkgo_q14 | Ginkgo - Proprietary | At {concentration} concentration, which of these two drugs would induce the upregulation of the {upregulated_genes} pathways in the Bladder/Urinary Tract cancer cell line {cell_line}? | Drug A/ Drug B | 560 | indication: 1/1, cell_line: 3/3, concentra-tion: 1/1, drug: 0/309 |
|  | ginkgo_q5 | Ginkgo - Proprietary | At {concentration} concentration, would {drug} treatment upregu-late {gene} expression in the Bladder/Urinary Tract cancer cell line {cell_line}? | Yes / No | 173508 | indication: 1/1, cell_line: 3/3, concentra-tion: 1/1, drug: 0/306, gene: 6890/11359 |
|  | ginkgo_q6 | Ginkgo - Proprietary | At {concentration} concentration, would {drug} treatment downregu-late {gene} expression in the Bladder/Urinary Tract cancer cell line {cell_line}? | Yes / No | 154858 | indication: 1/1, cell_line: 3/3, concentra-tion: 1/1, drug: 0/279, gene: 6176/11284 |
|  | ginkgo_q9 | Ginkgo - Proprietary | At {concentration} concentration, which of these two drugs would induce the upregulation of {upregulated_genes} and downregulation of {downregulated_genes} in the Bladder/Urinary Tract cancer cell line {cell_line}? | Drug A/ Drug B | 528 | indication: 1/1, cell_line: 3/3, concentra-tion: 1/1, drug: 0/306 |
| Histomics TCGA | histomics-density-qa-clean | TCGA | Based on their H&E-stained images, do {indication} samples show a high density of {cell type} compared to the average density of {cell type} observed across all cancer indications? | Yes / No | 150 | N/A |
| Healthy Tissues Proteomics | jiang_q1 | Quantitative Proteome Map of the Human Body, Jiang et al 2020 | Based on mass spectrometry data, is the {target} protein highly abundant in the {tissue} tissue (i.e. higher than the global median abundance across all proteins and tissues)? | Yes / No | 311720 | tissue: 32/32, target: 0/12621 |
|  | jiang_q2 | Quantitative Proteome Map of the Human Body, Jiang et al 2020 | Based on the tissue specificity score calculated on mass spectrometry data, is the protein abundance of {target} tissue-enriched (expressed at much higher levels in a subset of tissues compared to others, without being specific to one or very few tissue types)? | Yes / No | 9292 | target: 0/9290 |
|  | jiang_q3 | Quantitative Proteome Map of the Human Body, Jiang et al 2020 | Based on the tissue specificity score calculated on mass spectrometry data, is the protein abundance of {target} tissue-specific (expressed almost exclusively in one specific tissue and barely detected in other tissues)? | Yes / No | 4642 | target: 0/4642 |
|  | jiang_q4 | Quantitative Proteome Map of the Human Body, Jiang et al 2020 | Based on the tissue specificity score calculated on mass spectrometry data, is the {target} protein ubiquitously expressed (expressed in the majority or all tissues)? | Yes / No | 11320 | target: 0/11314 |
|  | jiang_q5 | Quantitative Proteome Map of the Human Body, Jiang et al 2020 | Is the mRNA expression of {target} positively correlated with its protein abundance across healthy tissues? | Yes / No | 4082 | target: 0/4082 |
|  | jiang_q7 | Quantitative Proteome Map of the Human Body, Jiang et al 2020 | Is the mRNA expression of {target} positively correlated with its protein abundance in {tissue} tissue? | Yes / No | 170214 | tissue: 31/31, target: 0/10992 |
| Baseline vs postNAC pa-tients | mosaic_pre_post_nact_q1 | MOSAIC - Proprietary | Would neoadjuvant chemotherapy upregulate {gene} expression in {in-dication} cancer patients? | Yes / No | 1226 | indication: 4/4, gene: 18/1176 |
|  | mosaic_pre_post_nact_q2 | MOSAIC - Proprietary | Would neoadjuvant chemotherapy downregulate {gene} expression in {indication} cancer patients? | Yes / No | 960 | indication: 4/4, gene: 3/947 |
| Gene expression patterns - Cell-type co-expression | mosaic_sn_coexpression_q1 | MOSAIC - Proprietary | Are {gene_1} and {gene_2} coexpressed in {cell_type} in {indication} patients? | Yes / No | 5302 | indication: 4/6, cell_type: 11/16, gene_1: 85/1491, gene_2: 50/2486 |
| Gene expression patterns - Spatial co-expression | mosaic_spt_coexpression_q1 | MOSAIC - Proprietary | Are {gene_1} and {gene_2} spatially coexpressed in {indication} pa-tients? | Yes / No | 262492 | indication: 10/10, gene_1: 7510/8779, gene_2: 12218/16135 |
| Drug response / sensitiv-ity | pharmacodb | PharmacoDB | Would the {indication} cancer cell line {cell_line} be sensitive to treatment with {drug}? | Yes / No | 281488 | indication: 28/28, drug: 0/2003, cell_line: 953/1012 |
| Cancer cells - Drug Per-turbation | tahoe_q14 | TAHOE-100M | At {concentration} uM concentration, which of these two drugs would induce the upregulation of the {upregulated_genes} hallmarks in the {indication} cancer cell line {cell_line}? | Drug A/ Drug B | 25530 | indication: 13/13, cell_line: 49/49, concen-tration: 3/3, drug: 0/376 |
|  | tahoe_q5 | TAHOE-100M | At {concentration} uM concentration, would {drug} treatment upregulate {gene} expression in the {indication} cancer cell line {cell_line}? | Yes / No | 617998 | indication: 13/13, cell_line: 49/49, concen-tration: 3/3, drug: 0/378, gene: 3544/7433 |
|  | tahoe_q6 | TAHOE-100M | At {concentration} uM concentration, would {drug} treatment downreg-ulate {gene} expression in the {indication} cancer cell line {cell_line}? | Yes / No | 671612 | indication: 13/13, cell_line: 49/49, concen-tration: 3/3, drug: 0/378, gene: 3699/7103 |
|  | tahoe_q9 | TAHOE-100M | At {concentration} uM concentration, which of these two drugs would induce the upregulation of {upregulated_genes} and downregulation of {downregulated_genes} in the {indication} cancer cell line {cell_line}? | Drug A/ Drug B | 26801 | indication: 13/13, cell_line: 49/49, concen-tration: 3/3, drug: 0/377 |

**Supplementary Table 2:** Factuality analysis in reasoning traces.

| **Metric / Dimension** | **Baseline** | **RL** | **RL+SFT** | **Sonnet 4.5** |
|---|---|---|---|---|
| **1. Global CoT and claim statistics** |  |  |  |  |
| Total CoTs Evaluated | 1,599 | 1,60 | 01,60 | 01,600 |
| Total Atomic Claims | 26,684 | 19,99 | 329,06 | 131,408 |
| Mean ± SD Claims per CoT | 16.68 ± 3.95 | 12.50 ± 2.59 | 18.16 ± 4.23 | 19.63 ± 2.46 |
| Mean Verified Fraction per CoT | 0.37 | 0.3 | 50.3 | 70.25 |
| Mean Flagged Fraction per CoT | 0.11 | 0.1 | 60.1 | 60.04 |
| Mean Unverifiable Fraction per CoT | 0.37 | 0.3 | 50.3 | 20.39 |
| Mean Not Checked Fraction per CoT | 0.12 | 0.1 | 10.1 | 30.29 |
| **2. Overall factuality grade distribution** |  |  |  |  |
| High Grade (≥80% verified) | 825 (51.6%) | 620 (38.8%) | 572 (35.8%) | 1,110 (69.4%) |
| Moderate Grade (60–79% verified) | 222 (13.9%) | 170 (10.6%) | 258 (16.1%) | 100 (6.2%) |
| Low Grade (<60% verified or >30% flagged) | 544 (34.0%) | 802 (50.1%) | 767 (47.9%) | 340 (21.2%) |
| Indeterminate (no checkable claims) | 8 |  | 8 | 350 |
| **3. Claim-normalized error densities (errors / 100 claims)** |  |  |  |  |
| Invalid Gene Symbols | 1.716 | 1.0 | 71.45 | 20.685 |
| Gene Symbol ↔ Name Mismatches | 0.956 | 1.32 | 51.29 | 40.411 |
| Fabricated PMIDs | 0.007 | 0.0 | 90.92 | 60 |
| Fabricated Author-Year Citations | 0.274 | 0.9 | 12.74 | 60.076 |
| Drug Mechanism Errors (Wrong MoA) | 9.62 | 14. | 111.48 | 62.557 |
| Mechanistic Regulation Polarity Errors | 0 |  | 0 | 00 |
| Invalid Pathway Names (Check 6A) | 2.987 | 3.85 | 63.32 | 11.687 |
| Invalid Protein Complex Spans | 1.165 | 1.76 | 11.58 | 60.971 |
| **4. Secondary entity-level error rates (% per Occurrence / affected CoTs)** |  |  |  |  |
| Gene Symbol Occurrence Invalid Rate (%) | 2.6% (458/17,708) | 1.7% (214/12,606) | 2.0% (422/20,807) | 1.8% (215/11,949) |
| CoTs with ≥1 Invalid Gene Symbol (%) | 10.9% (174) | 6.9% (111) | 12.9% (206) | 7.0% (112) |
| Gene Symbol ↔ Name Incorrect Pairings (%) | 8.3% (255/3,085) | 11.0% (265/2,403) | 10.8% (376/3,491) | 3.7% (129/3,498) |
| CoTs with ≥1 Symbol-Name Mismatch (%) | 13.7% (219) | 13.5% (216) | 18.9% (303) | 7.6% (121) |
| Fabricated PMIDs Rate (%) | 40.0% (2/5) | 52.9% (18/34) | 73.5% (269/366) | 0.0% (0/0) |
| CoTs with ≥1 Fabricated PMID | 2 | 1 | 311 | 90 |
| Fabricated Author-Year Citation Rate (%) | 84.9% (73/86) | 86.3% (182/211) | 80.8% (798/988) | 100.0% (24/24) |
| CoTs with ≥1 Fabricated Author-Year Citation | 49 | 11 | 738 | 620 |
| Genuine Drug MoA Errors (Wrong Target/Class) | 74.7% (2,567/3,437 | )74.9% (2,819/3,766 | )75.8% (3,338/4,406 | )59.6% (803/1,348) |
| CoTs Affected by Drug MoA Errors | 950 | 1,03 | 81,04 | 2549 |
| Invalid Pathway Names Rate (Check 6A %) | 22.6% (797/3,527) | 21.1% (771/3,650) | 23.5% (965/4,099) | 20.9% (530/2,530) |
| Incoherent Pathway-Gene Pairs Rate (Check 6B %) | 16.4% (577/3,527) | 22.2% (810/3,650) | 20.7% (848/4,099) | 15.3% (388/2,530) |
| Drug-Pathway Mismatch Rate (Check 6C %) | 3.4% (120/3,527) | 10.9% (397/3,650) | 6.9% (284/4,099) | 8.5% (216/2,530) |
| CoTs Affected by Invalid Pathways (6A) | 567 | 53 | 664 | 0415 |
| Invalid Protein Complex Spans Rate (%) | 40.4% (311/770) | 51.2% (352/688) | 46.9% (461/983) | 48.1% (305/634) |
| CoTs Affected by Invalid Protein Complexes (%) | 16.5% (264) | 18.4% (294) | 23.7% (379) | 16.1% (258) |
| **5. Dataset extreme performance bounds (mean verified fraction)** |  |  |  |  |
| Best Dataset (owkin/depmap_q1) | 0.56 | 0.6 | 20.5 | 90.34 |
| owkin/depmap_q1 High Grade % | 91.50% | 77.00% | 75.50% | 98.50% |
| Worst Dataset (owkin/gdpx2_q14) | 0.24 | 0.2 | 50.2 | 70.14 |
| owkin/gdpx2_q14 Low Grade % | 34.50% | 47.00% | 50.50% | 16% |

**Supplementary Figure 1.**
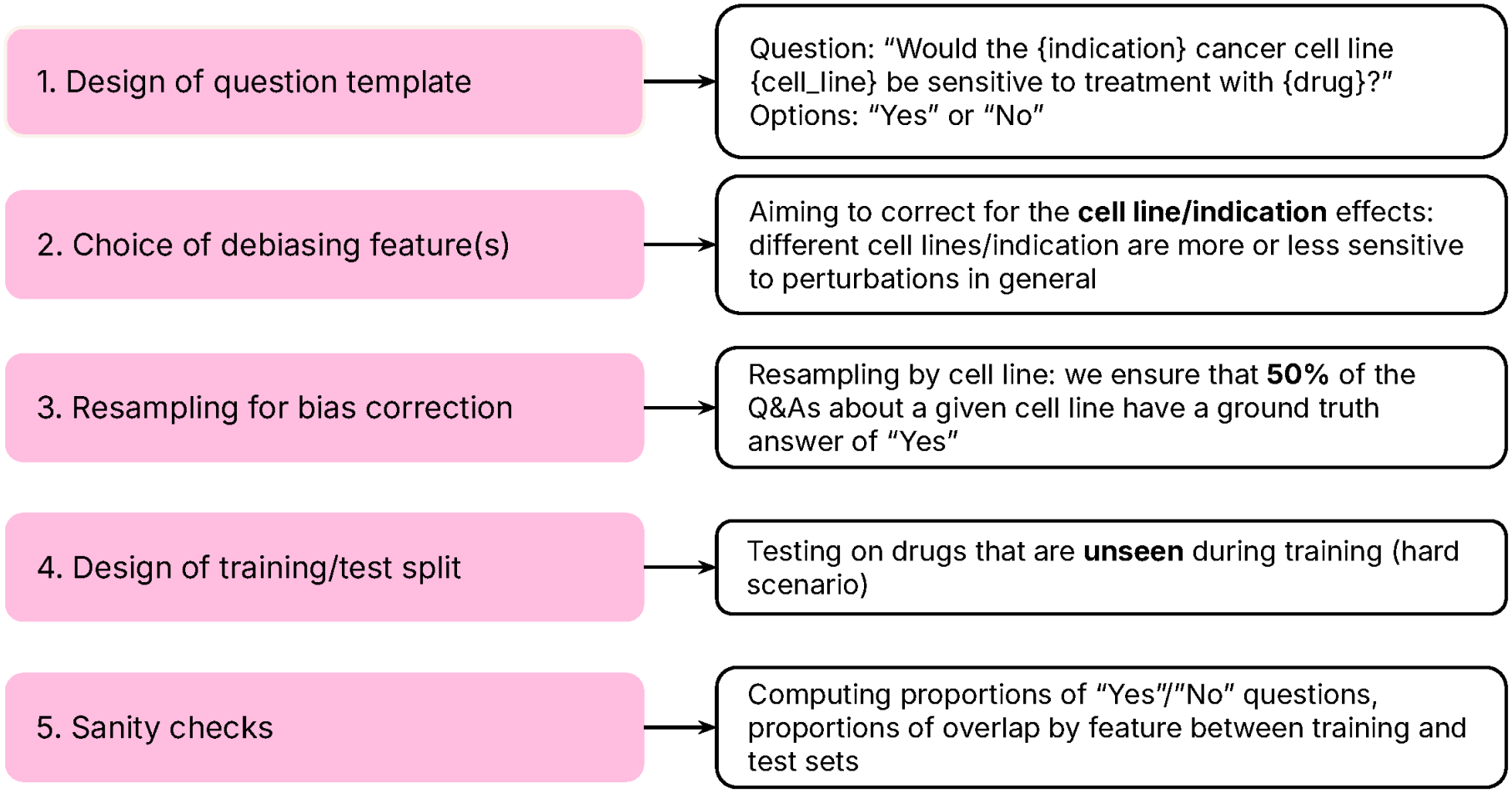
Overview of the Q&A generation strategy.

**Supplementary Figure 2.**
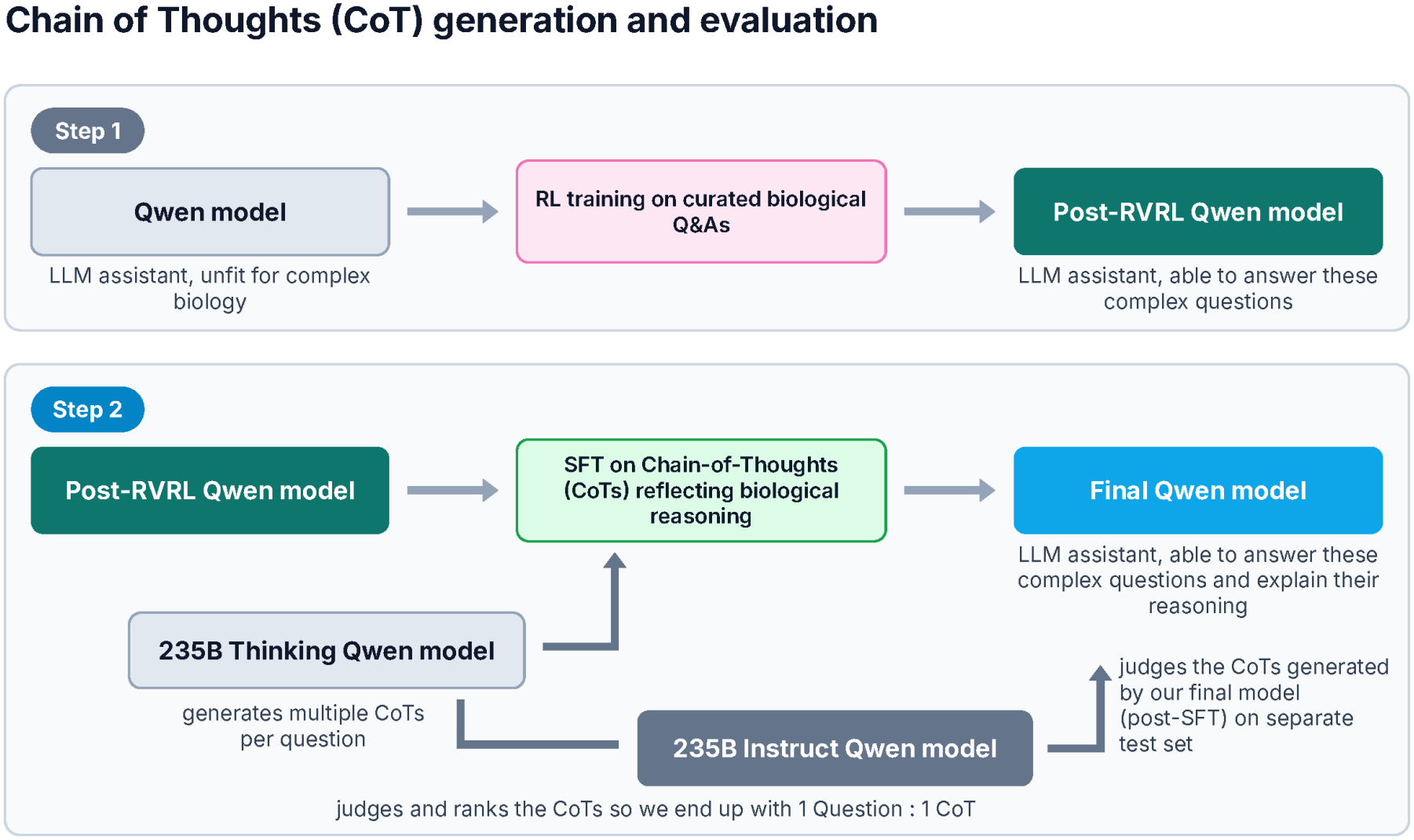
Overview SFT pipeline. Unified CoT Generation, Filtering & SFT Pipeline. From RLVR checkpoints to fine-tuned reasoning — selecting and scoring Chains-of-Thought for training and evaluation

## References

[1] Center for AI Safety et al. A benchmark of expert-level academic questions to assess AI capabilities. Nature 649, 1139–1146 (2026).

[2] Asperti, A., Naibo, A. & Coen, C. S. Thinking Machines: Mathematical Reasoning in the Age of LLMs. Big Data Cogn. Comput. 10, 38 (2026).

[3] Singhal, K. et al. Toward expert-level medical question answering with large language models. Nat. Med. 31, 943–950 (2025).

[4] Gu, Y. et al. Domain-Specific Language Model Pretraining for Biomedical Natural Language Processing. ACM Trans. Comput. Healthc. 3, 1–23 (2022).

[5] Levine, D. et al. Cell2Sentence: Teaching Large Language Models the Language of Biology. Preprint at 10.1101/2023.09.11.557287 (2024).

[6] Guo, D. et al. DeepSeek-R1 incentivizes reasoning in LLMs through reinforcement learning. Nature 645, 633–638 (2025).

[7] Fesser, L. et al. How Post-Training Shapes Biological Reasoning Models. Preprint at 10.48550/arXiv.2606.16517 (2026).

[8] Fang, A. et al. When Do Biological Reasoning Models Use Their Biological Inputs? Preprint at 10.48550/ARXIV.2610.00898 (2026).

[9] Bigaud, N. et al. OwkinZero: Accelerating Biological Discovery with AI. Preprint at 10.48550/arXiv.2508.16315 (2025).

[10] The Cancer Genome Atlas Research Network et al. The Cancer Genome Atlas Pan-Cancer analysis project. Nat. Genet. 45, 1113–1120 (2013).

[11] Li, Y. et al. Proteogenomic data and resources for pan-cancer analysis. Cancer Cell 41, 1397–1406 (2023).

[12] Jiang, L. et al. A Quantitative Proteome Map of the Human Body. Cell 183, 269–283.e19 (2020).

[13] Arafeh, R., Shibue, T., Dempster, J. M., Hahn, W. C. & Vazquez, F. The present and future of the Cancer Dependency Map. Nat. Rev. Cancer 25, 59–73 (2025).

[14] Smirnov, P. et al. PharmacoDB: an integrative database for mining in vitro anticancer drug screening studies. Nucleic Acids Res. 46, D994–D1002 (2018).

[15] Yang, W. et al. Genomics of Drug Sensitivity in Cancer (GDSC): a resource for therapeutic biomarker discovery in cancer cells. Nucleic Acids Res. 41, D955–D961 (2012).

[16] Zhang, J. et al. Tahoe-100M : A Giga-Scale Single-Cell Perturbation Atlas for Context-Dependent Gene Function and Cellular Modeling. Preprint at 10.1101/2025.02.20.639398 (2025).

[17] MOSAIC Consortium & Hoffmann, C. MOSAIC: Intra-tumoral heterogeneity characterization through large-scale spatial and cell-resolved multi-omics profiling. Preprint at 10.1101/2025.05.15.654189 (2025).

[18] https://www.owkin.com/data/mosaic.

[19] Yue, Y. et al. Does Reinforcement Learning Really Incentivize Reasoning Capacity in LLMs Beyond the Base Model? Preprint at 10.48550/arXiv.2504.13837 (2025).

